# HD_topQDA: High-dimensional topology-guided quadratic discriminant analysis

**DOI:** 10.64898/2026.12.07.772009

**Authors:** Stephan Komladzei, Mihaela E. Sardiu, Yanming Li

## Abstract

Quadratic discriminant analysis accommodates differences in covariance between classes, but requires regularization when the number of predictors exceeds the sample size. We propose HD_topQDA, which uses a reference network to define overlapping neighborhoods and a latent group lasso to estimate the linear discriminant direction. Separately estimated sparse precision matrices determine the quadratic term. We derive bounds for discriminant-vector estimation and excess classification risk, together with a minimum-signal condition for recovering the linear support. In simulations on chain, star, and irregular graphs, an independent reference sample from the target class improved recovery of the discriminant vector relative to estimation from the training sample alone. In applications to breast cancer chemotherapy response and two-year hepatocellular carcinoma recurrence, HD_topQDA attained areas under the receiver operating characteristic curve of 0.84 and 0.61, respectively, when applied to a second dataset. The breast cancer estimate is descriptive because the source datasets share records. The fitted linear coefficients identified connected groups of genes in the reference pathway.

## 1. Introduction

In transcriptomic studies, the number of genes routinely exceeds the number of samples. Sample covariance matrices are then singular, and screening genes one at a time can miss predictors that contribute jointly to classification.

Gene regulation, protein interactions, and signaling pathways induce dependence among transcript measurements (Chuang et al., 2007; Ideker and Krogan, 2012). Disease groups may differ in both mean expression and conditional associations. These two sources of signal motivate a classifier that uses a biological network to regularize estimation while allowing the covariance to vary by class.

Li et al. (2015) used sparse group lasso to incorporate arbitrary, potentially overlapping groups in multivariate regression. Yu and Liu (2016) used graph neighborhoods to define overlapping groups for regression. In a disease-prediction application, Zhou et al. (2023) used dependence among markers to combine marginally weak variants for prediction of late-stage age-related macular degeneration.

Linear discriminant analysis (LDA) assumes a common covariance across Gaussian classes and yields a linear boundary. Quadratic discriminant analysis (QDA) allows the covariance to vary by class (Hastie et al., 2009). Both require regularization when the sample covariance is singular or poorly conditioned (Bickel and Levina, 2004).

High-dimensional discriminant methods use covariance shrinkage, sparsity, or direct estimation of the discriminant direction (Friedman, 1989; Hastie et al., 1995; Bickel and Levina, 2008; Cai and Liu, 2011; Witten and Tibshirani, 2011; Mai et al., 2012; Xu et al., 2015; Cai and Zhang, 2018). Li et al. (2019) use screening for ultrahigh-dimensional multiclass LDA. The pooled covariance in LDA gives a linear decision rule even when classes differ in their dependence structure.

Regularized QDA methods include diagonal shrinkage and direct estimation of sparse decision functions (Pang et al., 2009; Sun and Zhao, 2015; Jiang et al., 2018; Cai and Zhang, 2021). The related netQDA method of Zhou et al. (2024) uses local predictor connections to identify differential expression and differential connections. HD_topQDA uses overlapping neighborhoods from a reference graph to penalize the linear direction and estimates the class-specific precision matrices separately for the quadratic term.

A reference graph can represent biological relationships shared across cohorts. Oldham et al. (2008) found conserved coexpression modules related to cell class across human brain expression datasets. Taylor et al. (2009) used a common protein interaction network in breast cancer and observed outcome-related differences in modular organization. Network preservation can be assessed directly using the framework of Langfelder et al. (2011).

In HD_topQDA, a single reference graph defines gene neighborhoods. The class-specific precision matrices describe conditional associations in each outcome group and may differ in both edge weights and support. Even if their off-diagonal supports agree, differences in their entries can give a nonzero quadratic term.

We derive error bounds for the network-regularized linear direction, establish a thresholded support recovery result, and connect parameter error to classification risk. We evaluate the method under six simulated network settings and apply it to breast cancer treatment response and hepatocellular carcinoma recurrence.

Proofs and additional simulation results are provided in the supplementary Appendix.

## 2. Methods

### 2.1. Model setup and notation

Let *X* ∈ ℝ^*p*^ and *Y* ∈ {1,2}. Assume *X*∣*Y* = *k* ∼ *N*_*p*_ (*µ*_*k*_, *∑*_*k*_), where *∑* _*k*_ is positive definite, 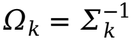, and *π*_*k*_ = *P*(*Y* = *k*) > 0. The Gaussian discriminant function, up to a common additive constant, is

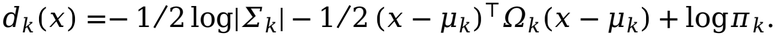

Write *δ* = *µ*_2_ − *µ*_1_, 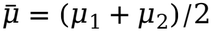, *D* = *Ω*_2_ − *Ω*_1_, and *β*^⋆^ = *Ω*_2_*δ*. Taking class 2 as the reference for the linear discriminant direction, define *Q* (*x*) = 2{*d*_1_ (*x*) − *d*_2_ (*x*)}. Direct expansion gives

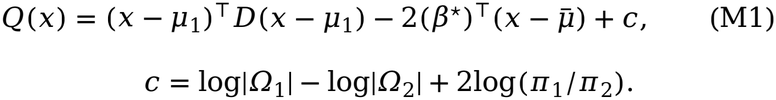

The Bayes rule assigns class 1 if *Q* (*x*) > 0 and class 2 otherwise. The precision determinant expression equals −log (|*∑*_1_|/|*∑*_2_|).

For training observations (*X*_*i*_, *Y*_*i*_), let *n*_*k*_ be the class counts and *n* = *n*_1_ + *n*_2_. Estimate the class means by 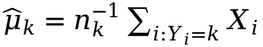, the priors by 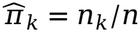, and define 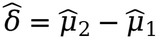 and 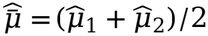. Let

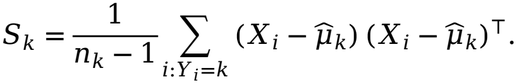

When *p* ≥ *n*_*k*_, *S*_*k*_ is singular, motivating regularized estimation of the precision matrices and discriminant direction.

Sparse precision matrix estimation

Following Friedman et al. (2008), estimate each precision matrix separately by graphical lasso:

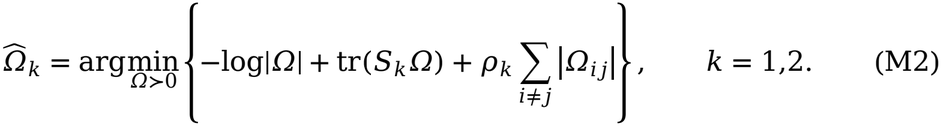

The off-diagonal penalty controls sparsity. Under a Gaussian model, zeros in the population precision matrix encode conditional independence. Define 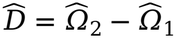. The separate graphical-lasso fits permit different class-specific sparsity patterns.

Network-guided estimation of the linear direction

The population direction satisfies Σ_2_*β*^⋆^ = *δ*. Let *E* be a symmetric binary reference adjacency matrix with *E*_*gg*_ = 1, and let *N*_*g*_ = {*i*: *E*_*ig*_ = 1}. The reference graph may be specified from biological knowledge or estimated from the reference class. The localization result assumes that the reference graph contains the support of *Ω*_2_.

Standardized off-diagonal precision entries are the negatives of the corresponding partial correlations. The reference graph defines the penalty for the linear direction. Each precision matrix is fitted separately.

For each *g*, let *P*_*g*_: 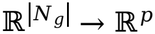 insert a vector into coordinates *N*_*g*_, putting zeros elsewhere.

For unrestricted latent blocks 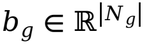, define

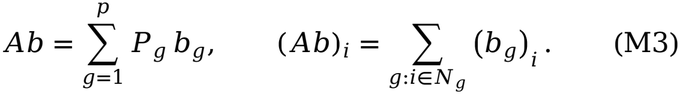

Here 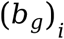 denotes the entry indexed by the original coordinate *i* ∈ *N*_*g*_. One population decomposition, when the reference graph contains the precision support, is 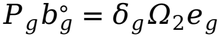, where *e*_*g*_ is the *g*th coordinate vector. The fitted blocks are obtained by minimizing the penalized objective below.

Let *Ŝ* denote the covariance estimate used only in the linear-component optimization. For the internal version, *Ŝ* = *S*_2_; for the external-reference version, it is the sample covariance from an independent reference-class sample from the same distribution. Define the expanded design

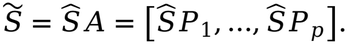

The estimator studied here uses equal neighborhood weights:

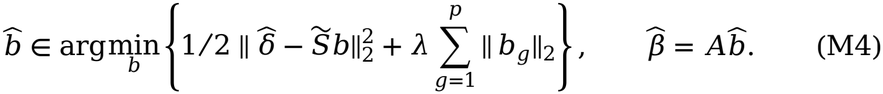

The latent group lasso penalizes each neighborhood block (Yuan and Lin, 2006; Yu and Liu, 2016). We use gglasso (Yang and Zou, 2015). The implementation must match the group weights and scaling in (M4). Dividing the squared-error loss by *p* rescales the numerical value of the penalty parameter.

We select linear features from the aggregate coefficients. Each neighborhood contains its own vertex, so *A* is surjective. The graph enters through the penalty, and overlapping neighborhoods may yield several decompositions of the same aggregate vector.

The HD_topQDA classification rule Compute the estimated score as

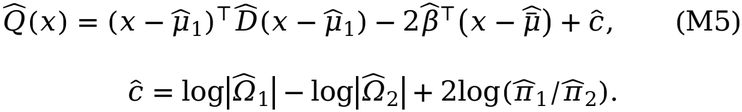

Assign class 1 when 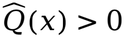 and class 2 otherwise. The log determinants are computed from the positive-definite precision estimates. The separately estimated linear direction 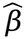 can differ from 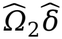.

At the population level, *∑*_1_ = *∑*_2_ implies *D* = 0 and recovers the LDA score. Figure 1 summarizes the workflow.

**Figure 1.**
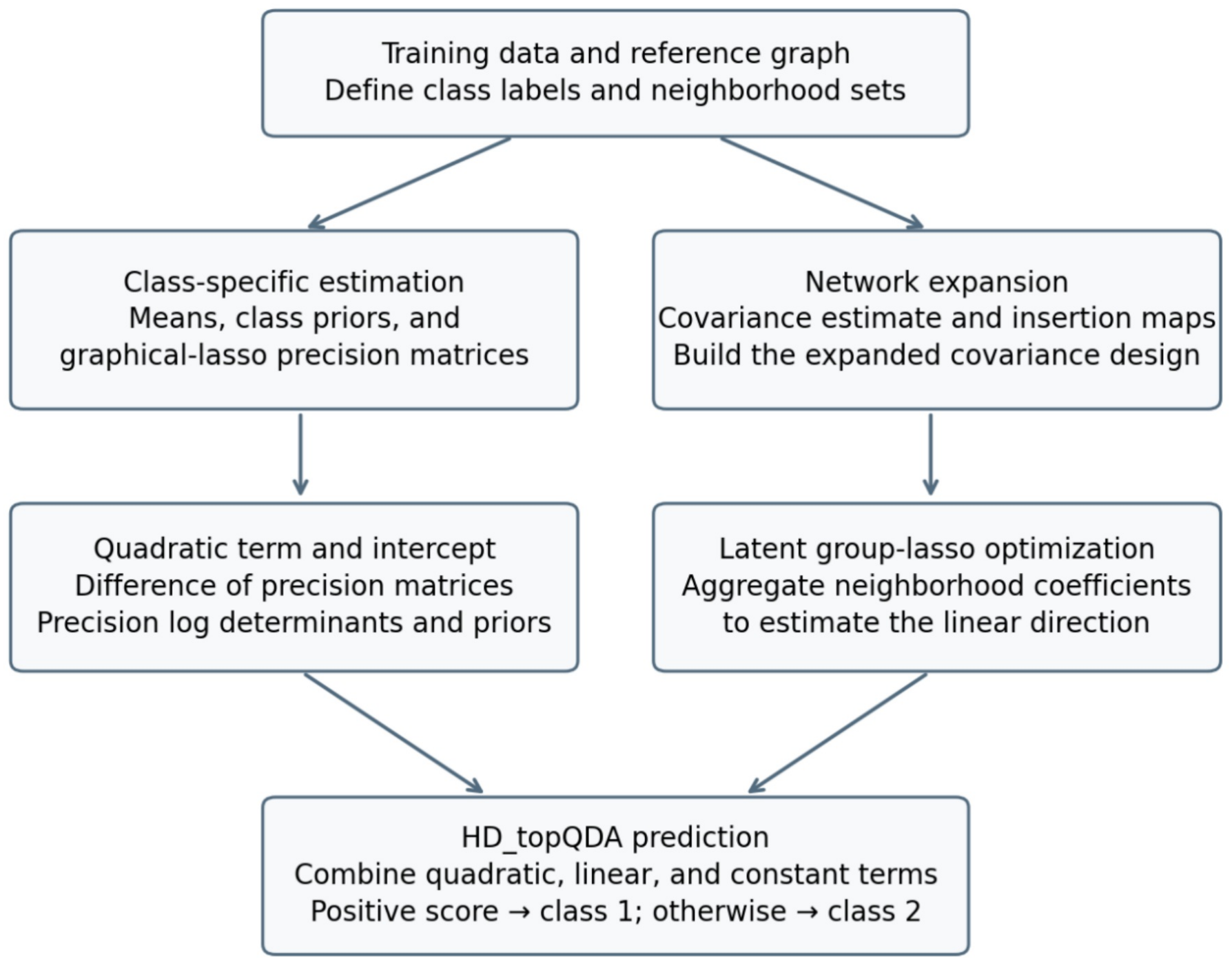
HD_topQDA workflow. The reference graph defines the latent neighborhood penalty for the linear direction. Class-specific precision estimates determine the quadratic term and the determinant contribution to the intercept. Alt text: The reference graph and training data feed parallel estimation of quadratic and linear terms that are combined for prediction.

### 2.2. Theoretical properties

We give bounds for the discriminant direction and classification risk and a condition for recovering the nonzero linear coefficients. The proofs use latent overlapping-group norms, restricted curvature, and plug-in risk arguments (Obozinski et al., 2011; Negahban et al., 2012; Audibert and Tsybakov, 2007). Proofs are in the Appendix.

#### Proposition 1

**Network localization and discriminative support**. Let *S*_*δ*_ = {*j*: *δ*_*j*_ ≠ 0}. If the reference graph contains all off-diagonal nonzeros of Ω_2_, then

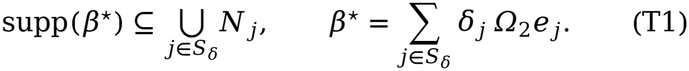

Each summand is supported within *N*_*j*_. For any latent estimate, supp 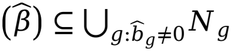, with possible strict inclusion because entries can be zero or cancel. For the full population QDA score, the coordinates on which the score depends are exactly

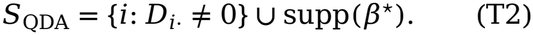

The linear and quadratic components can involve different feature sets. Network dependence can produce a nonzero linear discriminant coefficient even when the corresponding marginal mean difference is zero.

Define the latent neighborhood norm and its dual by

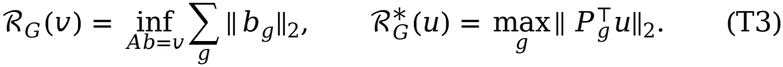

The infimum is attained, and (M4) is equivalent in its aggregate coefficients to minimizing 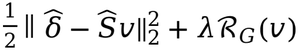. The norm, duality, and equivalence are proved in Appendix A2.

#### Theorem 2

**Discriminant vector estimation**. Set 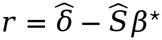 and assume λ > 0 satisfies 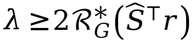. Define

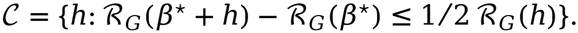

Assume constants *κ* > 0 and *Ψ*_*G*_ < ∞ satisfy ∥ *Ŝ h*∥_2_ ≥ *κ* ∥ *h*∥_2_ and ℛ _*G*_ (*h*) ≤ *Ψ* _*G*_ ∥ *h* ∥_2_ for every *h* ∈ *C*. Then every aggregate minimizer obeys

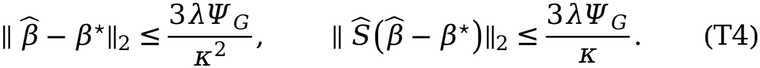

The curvature condition is imposed on aggregate error directions, including when *Ŝ* is singular. Although 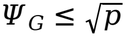 always holds, a smaller network-dependent bound requires additional structure.

#### Corollary 2.1

**Separated neighborhood structure**. Suppose *U* ⊇ supp (*β*^⋆^), every neighborhood lies wholly in *U* or wholly in *U*^*C*^, and *U* is covered by s neighborhoods. Then *Ψ*_*G*_ in Theorem 2 may be taken as 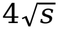, giving 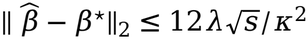. This corollary requires no neighborhoods crossing the boundary of *U*.

#### Proposition 2.2

**Covariance and mean estimation in the tuning level**. 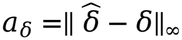,*a*_Σ_ = ∥ *Ŝ* − Σ_2_∥_max_, *m*_*G*_ = max_*g*_ |*N*_*g*_|, and *L* = ∥ *Ŝ* ^⊤^ ∥_∞→∞_, where the last norm is the maximum absolute row sum. Then

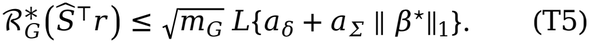

For Gaussian samples with bounded coordinate variances, *a*_*δ*_ has order 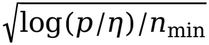 and *a* _*Σ*_ is bounded by a constant times 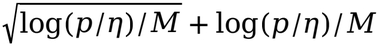, simultaneously with probability at least 1 − *η*, with constants adjusted as in Appendix A5. Here M is the reference covariance sample size. This bound includes error in the estimated covariance operator and allows dependence between *Ŝ* and 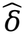. A larger *M* reduces the covariance-estimation contribution when the reference sample follows the target class distribution. The quantities *L*,*m* _*G*_, ∥ *β*^⋆^∥_1_, and *κ* may also change with dimension.

#### Theorem 3

**Thresholded linear feature recovery**. Suppose 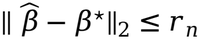 on an event *ℰ*_*n*_. Define 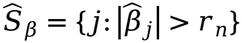. If 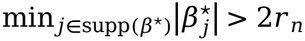, then *Ŝ*_*β*_ = supp (*β*^⋆^) on *ℰ*_*n*_. Thus selection is consistent if *P*(*ℰ*_*n*_) → 1 and this minimum-signal condition holds. The theorem concerns recovery of aggregate linear coefficients after thresholding.

#### Proposition 4

**Precision error propagation**. Let 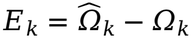. For any matrix norm, 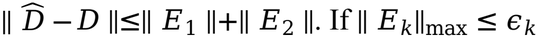 and every row of *E*_*k*_ has at most *q*_*k*_ nonzeros, including its diagonal, then

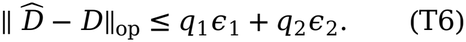

If λ_min_ (*Ω*_*k*_)≥ *m* > 0 and ∥ *E*_*k*_∥_op_ ≤ *m*/2, then

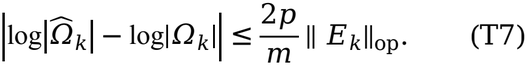

The row-support condition applies to the estimation error. Rates for the graphical lasso require covariance concentration, conditioning, incoherence and sample-size assumptions (Ravikumar et al., 2011). The log-determinant bound carries an explicit factor of *p*.

#### Theorem 5

**Prediction risk from score error**. Let *g*^⋆^ be the Bayes rule in (M1), 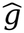 the rule in (M5), and *R*(*g*) = *P*{*g* (*X*) ≠ *Y*} for an independent test observation from the same population. Conditional on the training data, suppose a measurable set *A* satisfies *P*_*X*_ (*A*^*C*^) ≤ *τ* and 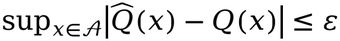. Then

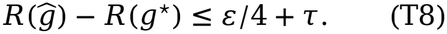

If, in addition, *P*_*X*_{0 < |*Q* (*X*)| ≤ *t*} ≤ *C*_0_ *t*^*α*^ for 0 < *t* ≤ *t*_0_, with *α* ≥ 0, then for *ε* ≤ *t*_0_,

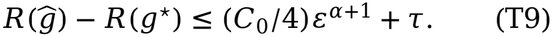

If the score bound holds on training events with probability tending to one and *ε, τ* → 0, the conditional excess risk converges to zero in probability. The corresponding expected excess risk also tends to zero because risk is bounded.

#### Proposition 5.1

**Parameter errors and score error**. Define 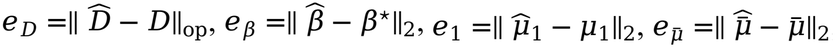, and *e*_*c*_ = |*ĉ* − *c*|. On a set with ∥ *x* − µ_1_∥_2_ ≤ *B* and 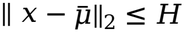,

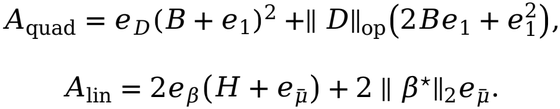

Then

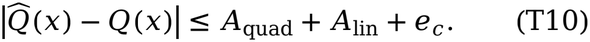

Equation (T10) links parameter estimation to prediction risk. Since *B* and *H* can grow with p, their growth enters the score-error bound. The appendix gives a Gaussian high-probability set and an explicit prior-intercept bound.

## 3. Simulation study

We compared HD_topQDA with nine classifiers: variable-selection diagonal LDA (vDLDA), mLDA, high-dimensional discriminant analysis (HDDA), diagonal QDA (DQDA), high-dimensional regularized discriminant analysis (HDRDA), diagonal LDA (DLDA), lasso, ridge, and elastic net (Duarte, n.d.; Li et al., 2019; Bergé et al., 2012; Kuhn and Ramey, 2021; Friedman et al., 2010; Tay et al., 2023). We generated independent training and test data from two Gaussian classes with *p* = 100 predictors and n ∈ {50,100,200} observations per class. The first class had mean ***µ***_1_ = 0. The second class mean ***µ***_2_ had entries of ±0.5 in 30 signal coordinates and zeros elsewhere. The precision matrices contained three 10 × 10 signal blocks in a 100 × 100 matrix (Figure 2). We considered chains, stars, and Erdős–Rényi graphs with independent edge probability 0.3. Nonzero off-diagonal entries were drawn from [−1.5, − 0.5] ∪ [0.5,1.5], with equal probability assigned to the two intervals. Initial diagonal entries in the signal blocks were drawn from *U* (0.8,12). The other 70 predictors had unit precision and were independent of all other predictors.

**Figure 2.**
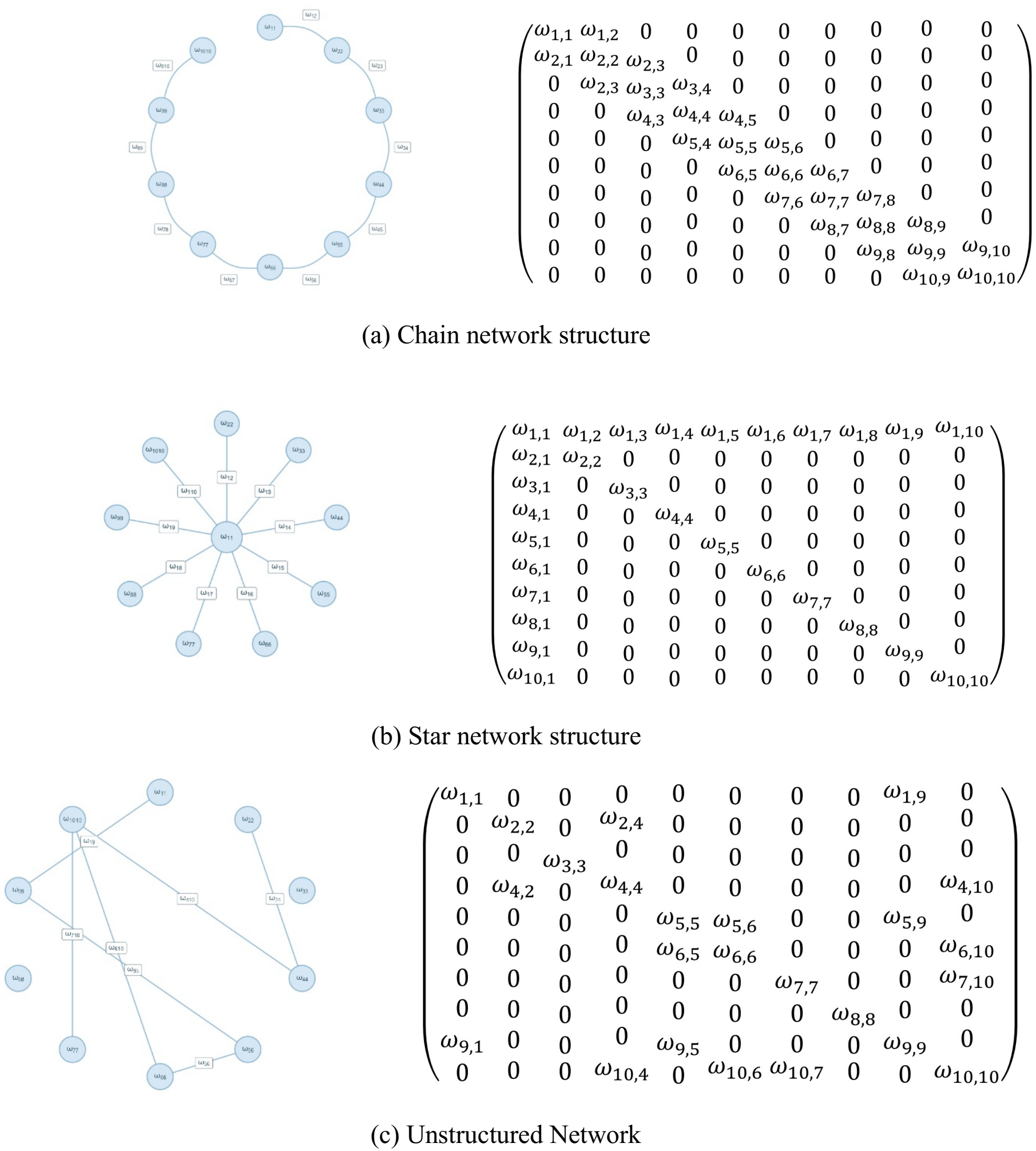
Simulated network topologies and their precision matrices. Each row shows a graph and the corresponding precision matrix for one signal block. The chain connects adjacent vertices, the star connects each leaf to a common hub, and the Erdős–Rényi graph places edges independently with probability 0.3. Alt text: Three simulated graphs, shown alongside precision matrices, illustrate chain, hub-and-spoke, and irregular sparse connections.

We used two positive-definiteness corrections. The first adjusted the eigenvalues of the generated blocks. The second set each diagonal entry to the larger of a prespecified baseline and the sum of absolute off-diagonal entries in its row plus a positive constant. The latter preserves the off-diagonal entries. Crossing the two corrections with the three network topologies gives six scenarios.

The two versions of HD_topQDA use the same reference graph, precision-estimation procedure, and score formula. HD_topQDA-ext estimates the covariance in the expanded design from 10,000 observations drawn independently from the reference-class distribution. HD_topQDA-int estimates this covariance from the reference-class training observations. Both data applications use HD_topQDA-int.

We assessed linear feature selection by the false positive rate

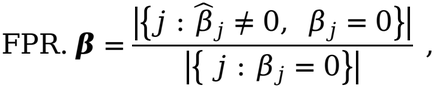

and the false negative rate

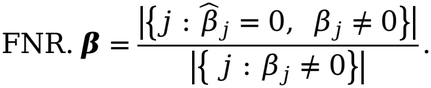

We compared estimated and true discriminant coefficients by mean squared error

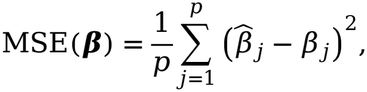

and mean absolute error

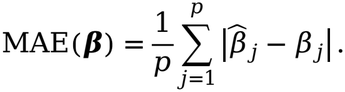

Classification metrics were sensitivity

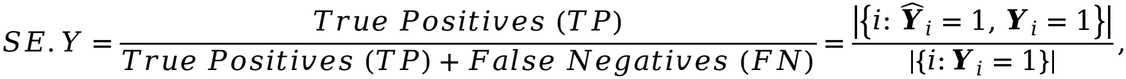

specificity

Specificity = TN / (TN + FP), where class 2 is the negative class and TN and FP are counted among observations with Y = 2.

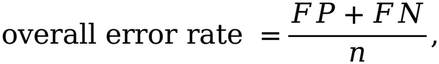

and the area under the receiver operating characteristic curve (ROC-AUC).

Each scenario and sample size was replicated 100 times. Tables 1 and 2 report the eigenvalue-corrected chain and irregular-graph results for 50 and 100 observations per class. The remaining results appear in Appendix Tables S1–S6.

**Table 1.** Eigenvalue-corrected chain simulations. Entries are means (standard deviations) across 100 replications. FPR and FNR are the false positive and false negative rates for linear support recovery. MSE and MAE measure coefficient error. SE and SP denote sensitivity and specificity. Dashes denote unreported metrics.

|  | Variable Selection |  | Coefficient Estimation |  | Outcome Prediction |  |  |  |
| Methods | FPR.***β*** | FNR.***β*** | MSE.***β*** | MAE.***β*** | SE.***Y*** | SP.***Y*** | Error Rate | ROC-AUC |
|---|---|---|---|---|---|---|---|---|
| p=100, n=50 |  |  |  |  |  |  |  |  |
| HD_topQDA-ext | 0.04 (0.02) | 0.10 (0.04) | **0.09** (0.04) | **0.13** (0.02) | 0.98 (0.02) | 0.96 (0.03) | 0.03 (0.02) | 0.9977 (0.002) |
| HD_topQDA-int | 0.29 (0.04) | 0.69 (0.09) | 0.68 (0.07) | 0.48 (0.04) | 0.97 (0.02) | 0.94 (0.04) | 0.05 (0.02) | 0.99 (0.005) |
| vDLDA | **0.01** (0.01) | 0.69 (0.06) | 0.81 (0.07) | 0.43 (0.02) | 0.77 (0.08) | 0.76 (0.09) | 0.23 (0.06) | 0.84 (0.06) |
| mLDA | - | - | - | - | 0.86 (0.06) | 0.87 (0.06) | 0.14 (0.04) | 0.94 (0.03) |
| HDDA | - | - | - | - | **0.99** (0.02) | **0.99** (0.01) | **0.01** (0.01) | **0.9996** (0.001) |
| DQDA | - | - | - | - | 0.90 (0.05) | 0.92 (0.05) | 0.09 (0.03) | 0.71 (0.05) |
| HDRDA | - | - | - | - | 0.58 (0.13) | 0.62 (0.13) | 0.40 (0.07) | 0.56 (0.05) |
| DLDA | - | - | - | - | 0.80 (0.07) | 0.80 (0.07) | 0.20 (0.05) | 0.61 (0.06) |
| LASSO | 0.05 (0.10) | 0.78 (0.15) | 0.71 (0.05) | 0.42 (0.03) | 0.52 (0.09) | 0.86 (0.12) | 0.31 (0.05) | 0.69 (0.05) |
| Ridge | 1.00 (0.00) | **0.00** (0.00) | 0.67 (0.00) | 0.40 (0.00) | 0.50 (0.07) | 0.95 (0.04) | 0.28 (0.05) | 0.72 (0.05) |
| Elastic Net | 0.05 (0.10) | 0.76 (0.17) | 0.70 (0.03) | 0.41 (0.02) | 0.51 (0.07) | 0.87 (0.08) | 0.31 (0.05) | 0.69 (0.05) |
| p=100, n=100 |  |  |  |  |  |  |  |  |
| HD_topQDA-ext | 0.03 (0.01) | 0.07 (0.03) | **0.05** (0.02) | **0.10** (0.02) | **0.99** (0.01) | **1.00** (0.01) | **0.01** (0.01) | **0.9998** (0.0003) |
| HD_topQDA-int | 0.15 (0.03) | 0.36 (0.07) | 0.49 (0.19) | 0.38 (0.07) | 0.99 (0.01) | 0.99 (0.01) | 0.01 (0.01) | 0.9995 (0.0006) |
| vDLDA | **0.02** (0.02) | 0.43 (0.07) | 0.91 (0.06) | 0.45 (0.02) | 0.83 (0.05) | 0.83 (0.07) | 0.17 (0.04) | 0.91 (0.03) |
| mLDA | - | - | - | - | 0.89 (0.04) | 0.90 (0.04) | 0.10 (0.03) | 0.96 (0.01) |
| HDDA | - | - | - | - | 0.99 (0.01) | 0.99 (0.01) | **0.01** (0.01) | 0.9997 (0.0004) |
| DQDA | - | - | - | - | 0.93 (0.03) | 0.95 (0.03) | 0.06 (0.03) | 0.71 (0.04) |
| HDRDA | - | - | - | - | 0.86 (0.05) | 0.87 (0.04) | 0.13 (0.03) | 0.70 (0.04) |
| DLDA | - | - | - | - | 0.84 (0.05) | 0.84 (0.06) | 0.16 (0.04) | 0.60 (0.05) |
| LASSO | 0.03 (0.06) | 0.69 (0.13) | 0.72 (0.03) | 0.42 (0.01) | 0.50 (0.05) | 0.94 (0.04) | 0.28 (0.03) | 0.72 (0.03) |
| Ridge | 1.00 (0.00) | **0.00** (0.00) | 0.68 (0.02) | 0.40 (0.01) | 0.50 (0.05) | 0.98 (0.02) | 0.26 (0.03) | 0.74 (0.03) |
| Elastic Net | 0.04 (0.08) | 0.65 (0.17) | 0.71 (0.03) | 0.41 (0.01) | 0.51 (0.05) | 0.95 (0.04) | 0.27 (0.03) | 0.73 (0.03) |

**Table 2.** Eigenvalue-corrected irregular-graph simulations. Entries are means (standard deviations) across 100 replications. Metrics are defined in Table 1.

|  | Variable Selection |  | Coefficient Estimation |  | Outcome Prediction |  |  |  |
| Methods | FPR.***β*** | FNR.***β*** | MSE.***β*** | MAE.***β*** | SE.***Y*** | SP.***Y*** | Error Rate | ROC-AUC |
|---|---|---|---|---|---|---|---|---|
| p=100, n=50 |  |  |  |  |  |  |  |  |
| HD_topQDA-ext | 0.06 (0.02) | **0.14** (0.04) | **0.18** (0.10) | **0.19** (0.05) | 0.99 (0.01) | **0.97** (0.03) | **0.02** (0.02) | **0.9990** (0.001) |
| HD_topQDA-int | 0.31 (0.04) | 0.72 (0.09) | 0.72 (0.08) | 0.50 (0.04) | 0.98 (0.02) | 0.94 (0.04) | 0.04 (0.02) | 0.9967 (0.003) |
| vDLDA | **0.02** (0.02) | 0.72 (0.05) | 0.75 (0.07) | 0.42 (0.02) | 0.74 (0.09) | 0.67 (0.10) | 0.30 (0.05) | 0.76 (0.06) |
| mLDA | - | - | - | - | 0.75 (0.07) | 0.73 (0.08) | 0.26 (0.05) | 0.82 (0.05) |
| HDDA | - | - | - | - | **1.00** (0.01) | 0.99 (0.01) | 0.006 (0.008) | 0.9998 (0.0004) |
| DQDA | - | - | - | - | 0.93 (0.04) | 0.96 (0.04) | 0.06 (0.03) | 0.78 (0.05) |
| HDRDA | - | - | - | - | 0.58 (0.13) | 0.63 (0.12) | 0.40 (0.07) | 0.55 (0.05) |
| DLDA | - | - | - | - | 0.73 (0.08) | 0.75 (0.09) | 0.26 (0.05) | 0.61 (0.06) |
| LASSO | 0.07 (0.11) | 0.78 (0.12) | 0.72 (0.04) | 0.41 (0.03) | 0.50 (0.07) | 0.81 (0.10) | 0.34 (0.06) | 0.66 (0.06) |
| Ridge | 1.00 (0.00) | 0.00 (0.00) | 0.68 (0.00) | 0.40 (0.00) | 0.49 (0.08) | 0.91 (0.05) | 0.30 (0.05) | 0.70 (0.05) |
| Elastic Net | 0.10 (0.13) | 0.70 (0.16) | 0.71 (0.02) | 0.41 (0.02) | 0.50 (0.08) | 0.83 (0.12) | 0.34 (0.06) | 0.67 (0.06) |
| p=100, n=100 |  |  |  |  |  |  |  |  |
| HD_topQDA-ext | **0.04** (0.02) | 0.10 (0.05) | **0.11** (0.06) | **0.15** (0.04) | **1.00** (0.005) | 0.996 (0.01) | 0.004 (0.004) | **1.00** (0.0001) |
| HD_topQDA-int | 0.15 (0.03) | 0.35 (0.07) | 0.52 (0.19) | 0.39 (0.07) | 0.99 (0.01) | 0.99 (0.01) | 0.01 (0.01) | 0.9998 (0.0003) |
| vDLDA | 0.02 (0.02) | 0.48 (0.11) | 0.80 (0.07) | 0.43 (0.02) | 0.74 (0.07) | 0.76 (0.08) | 0.25 (0.05) | 0.82 (0.05) |
| mLDA | - | - | - | - | 0.78 (0.06) | 0.80 (0.05) | 0.21 (0.03) | 0.87 (0.03) |
| HDDA | - | - | - | - | 0.997 (0.01) | **0.998** (0.005) | **0.003** (0.003) | **1.00** (0.0001) |
| DQDA | - | - | - | - | 0.96 (0.02) | 0.97 (0.02) | 0.04 (0.01) | 0.78 (0.04) |
| HDRDA | - | - | - | - | 0.86 (0.05) | 0.88 (0.04) | 0.13 (0.03) | 0.69 (0.05) |
| DLDA | - | - | - | - | 0.74 (0.06) | 0.81 (0.07) | 0.22 (0.04) | 0.60 (0.05) |
| LASSO | 0.08 (0.12) | 0.63 (0.12) | 0.73 (0.03) | 0.42 (0.02) | 0.50 (0.05) | 0.93 (0.04) | 0.28 (0.03) | 0.72 (0.03) |
| Ridge | 1.00 (0.00) | **0.00** (0.00) | 0.69 (0.01) | 0.40 (0.01) | 0.50 (0.05) | 0.96 (0.03) | 0.27 (0.03) | 0.73 (0.03) |
| Elastic Net | 0.08 (0.12) | 0.56 (0.14) | 0.72 (0.02) | 0.41 (0.01) | 0.50 (0.04) | 0.94 (0.05) | 0.28 (0.04) | 0.72 (0.04) |

In Tables 1 and 2, HD_topQDA-ext had false negative rates of 0.07–0.14 and coefficient mean squared errors of 0.05–0.18. The corresponding ranges for the competing methods that report both metrics, excluding ridge for the sparsity comparison, were 0.43–0.78 and 0.67–0.91. HD_topQDA-ext and HDDA both attained classification error rates of approximately 0.03 or lower in these settings.

HD_topQDA-int had error rates of 0.01–0.05 and AUCs of at least 0.99 in Tables 1 and 2. Its false negative rates fell from 0.69–0.72 at 50 observations per class to 0.35–0.36 at 100 observations per class. Over the same increase in sample size, the coefficient mean squared error fell from 0.68–0.72 to 0.49–0.52.

The internal and external versions were closer in classification than in coefficient recovery. The external version had access to a large sample from the target reference class, so the comparison measures the benefit of that additional covariance information.

## 4. Applications

We analyzed two binary outcomes from tumor expression profiles: pathologic complete response (pCR) after neoadjuvant chemotherapy in breast cancer and recurrence within two years of resection in hepatocellular carcinoma (HCC). We used the same nine comparators as in the simulations. For each application, we retained genes measured in both source datasets and standardized expression gene by gene.

We obtained the KEGG Pathways in Cancer graph (hsa05200) using KEGGgraph, expanded complex nodes into their constituent genes, and treated the edges as undirected. The resulting graph contained 468 genes and 2,006 edges. Each application used the induced graph on the retained predictors.

### 4.1. Pathologic Complete Response to Neoadjuvant Chemotherapy in Breast Cancer

Pathologic complete response is defined here as the absence of residual invasive disease in the breast and axillary lymph nodes after neoadjuvant chemotherapy (Cortazar et al., 2014). We trained on pretreatment biopsies from GSE25066 (Hatzis et al., 2011), with 99 pCR and 389 residual disease (RD) records after excluding missing outcomes. We applied the models to GSE20194 (Popovici et al., 2010), with 56 pCR and 222 RD records. Both series used Affymetrix U133A arrays (GPL96). The analysis used the KEGG genes represented in the expression data. The two GEO series share patient records (Wang and Wu, 2026), so the GSE20194 results are descriptive for the records analyzed.

In GSE20194 (Table 3), HD_topQDA and ridge each had an AUC of 0.84. At the reported thresholds, HD_topQDA had sensitivity 0.64 and specificity 0.91, compared with 0.43 and 0.99 for ridge. vDLDA, DQDA, and diagonal LDA each had an AUC of 0.82. Lasso and elastic net had sensitivities of 0.00 and 0.04, respectively.

**Table 3.** Classification of pathologic complete response in breast cancer. Models were fitted in GSE25066 and applied to GSE20194. The two accessions share patient records.

|  | **GSE25066 (training)** |  |  | **GSE20194 (external)** |  |  |
| **Method** | **Sensitivity** | **Specificity** | **ROC-AUC** | **Sensitivity** | **Specificity** | **ROC-AUC** |
|---|---|---|---|---|---|---|
| **HD_topQDA** | 1.00 | 0.87 | 1.00 | 0.64 | 0.91 | 0.84 |
| **vDLDA** | 0.68 | 0.72 | 0.81 | 0.52 | 0.82 | 0.82 |
| **mLDA** | 0.71 | 0.75 | 0.81 | 0.50 | 0.84 | 0.73 |
| **HDDA** | 0.97 | 0.80 | 0.96 | 0.50 | 0.90 | 0.80 |
| **DQDA** | 0.79 | 0.77 | 0.85 | 0.43 | 0.87 | 0.82 |
| **HDRDA** | 1.00 | 1.00 | 1.00 | 0.04 | 1.00 | 0.55 |
| **dlda** | 0.73 | 0.71 | 0.81 | 0.61 | 0.80 | 0.82 |
| **LASSO** | 0.00 | 1.00 | 0.79 | 0.00 | 1.00 | 0.79 |
| **Ridge** | 0.79 | 1.00 | 0.99 | 0.43 | 0.99 | 0.84 |
| **Elastic Net** | 0.02 | 1.00 | 0.82 | 0.04 | 1.00 | 0.82 |

HD_topQDA selected 89 genes. Of these, 82 formed 13 connected components in the KEGG graph (Figure 3). A post hoc Welch test with Benjamini–Hochberg adjustment identified marginal expression differences for 34 of the selected genes (Benjamini and Hochberg, 1995). Lasso and elastic net selected 3 and 15 genes, respectively. Eighty HD_topQDA genes were selected by neither comparator. The components contained genes related to proliferation (including CCND1, CCNA2, and SKP2), nuclear receptor signaling (ESR1, AR, RARA, and PPARD), and cytokine signaling (including IL15, STAT1, and STAT3). Proliferation and immune infiltration have been associated with pCR after neoadjuvant chemotherapy (Stover et al., 2016; Denkert et al., 2010). Other components included hypoxia, angiogenesis, and apoptosis genes. Figure 4 compares limma estimates of marginal expression differences with the absolute discriminant coefficients for the 20 highest-ranked genes (Ritchie et al., 2015). SKP2, CCNA2, CKS1B, HIF1A, and PPARD had higher expression in pCR tumors, whereas ESR1, CCND1, AR, and RARA had lower expression. Eleven of the 20 genes fell outside the differential-expression threshold used for the figure.

**Figure 3.**
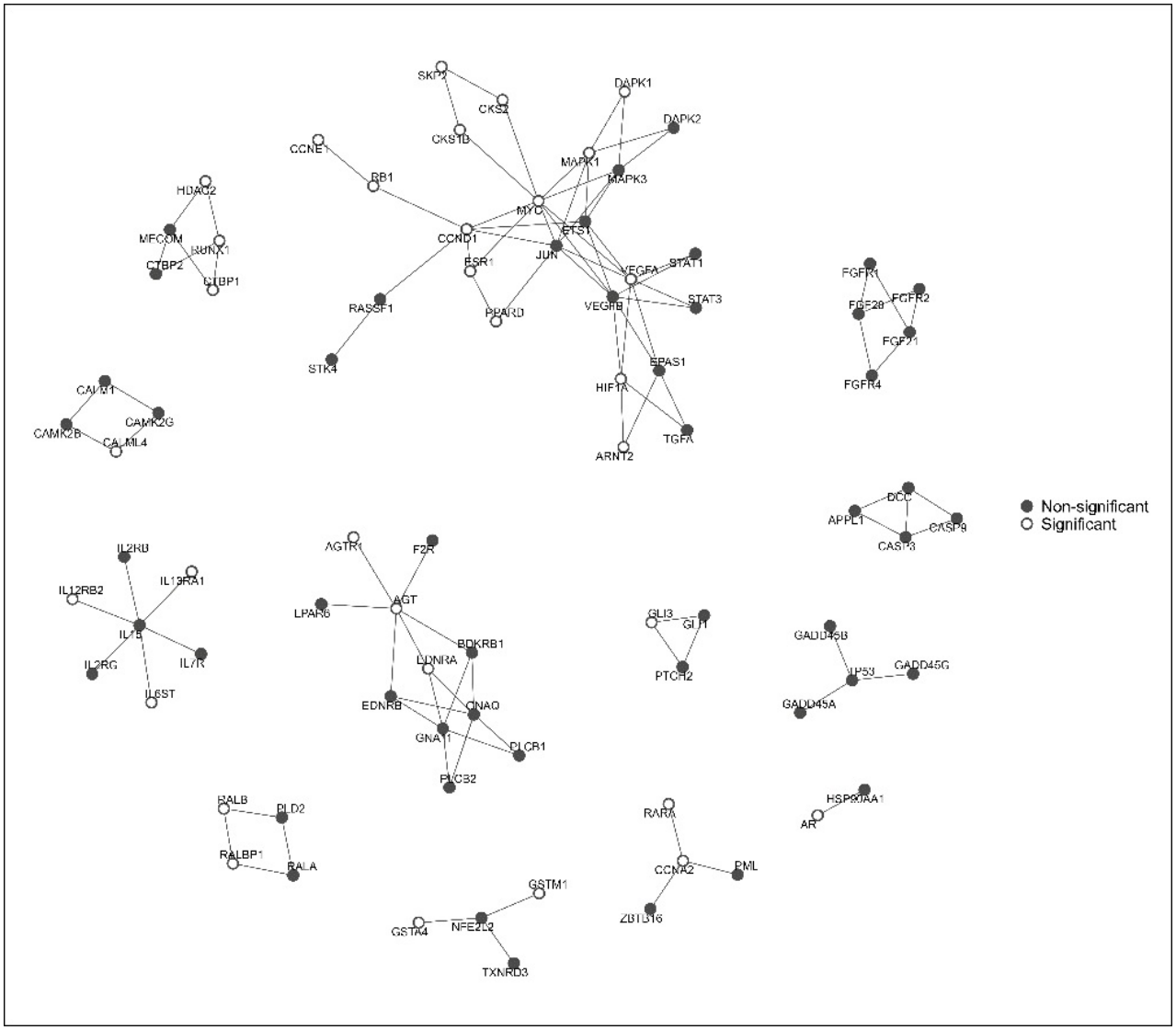
KEGG connections among genes selected for pCR in GSE25066. Hollow nodes indicate an adjusted p-value below 0.05 in the post hoc Welch test. Solid nodes indicate other selected genes. Alt text: A graph shows connected groups of selected breast cancer genes, with hollow and filled nodes distinguishing marginal test results.

**Figure 4.**
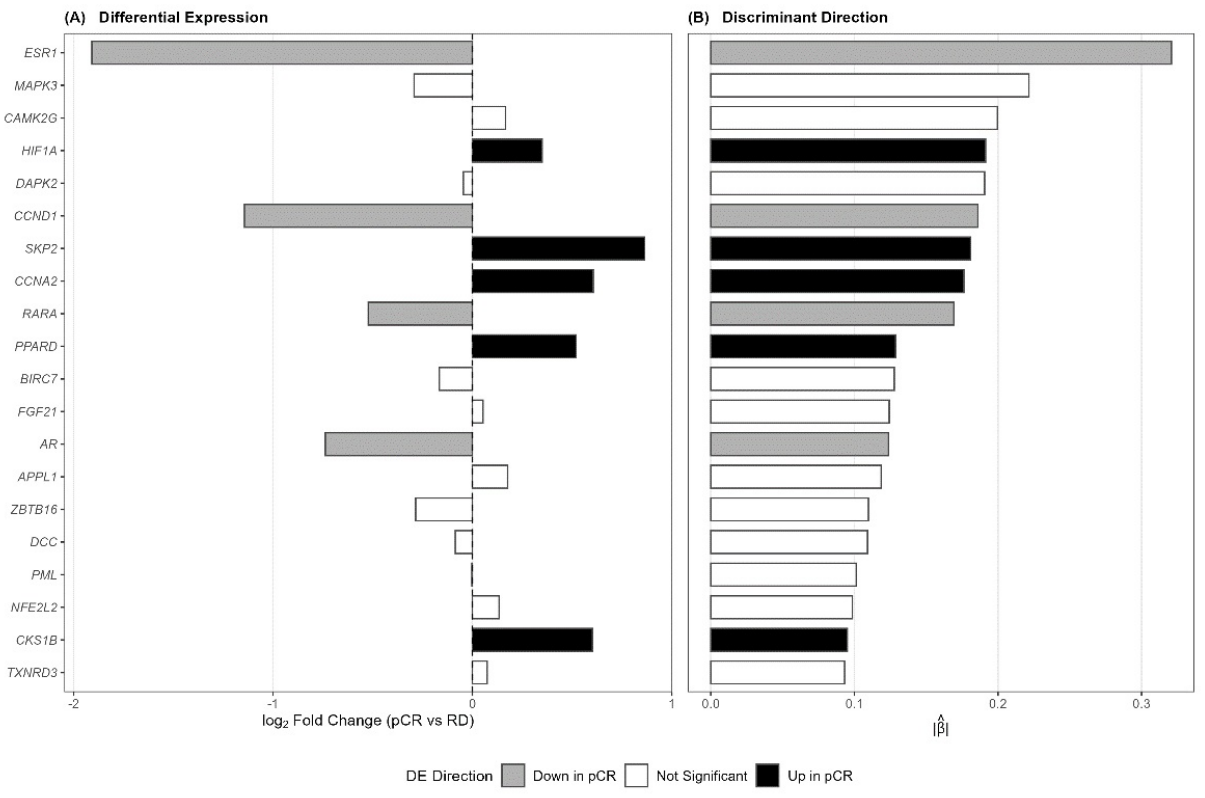
The 20 largest absolute linear coefficients for pCR. Panel A shows the limma log_2_ fold change for pCR versus RD. Panel B shows absolute coefficient magnitudes. Gray and black indicate lower and higher expression in pCR, respectively, among genes meeting the differential-expression threshold. White indicates the remaining genes. Alt text: Two aligned bar plots compare marginal fold changes and the magnitude of the 20 largest linear coefficients for breast cancer response.

In GSE20194, 46 of 114 estrogen receptor (ER)-negative patients and 10 of 164 ER-positive patients achieved pCR. The score AUC was 0.84 (95% CI, 0.77–0.92) in the ER-negative group and 0.76 (95% CI, 0.57–0.96) in the ER-positive group (Figure 5).

**Figure 5.**
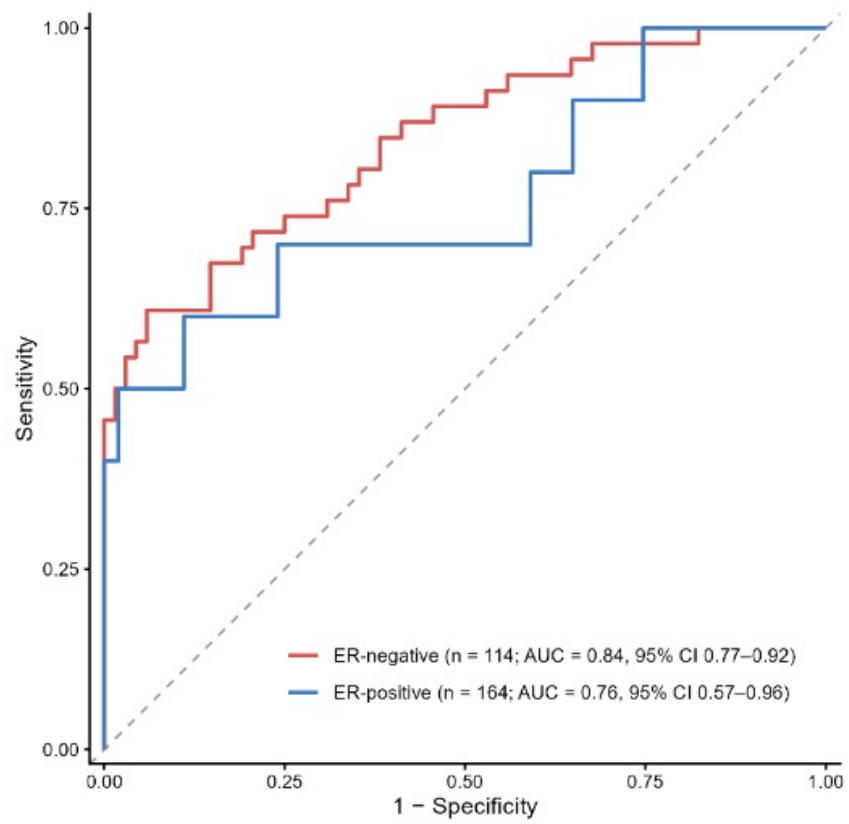
ROC curves for the HD_topQDA score by ER status in GSE20194. The ER-negative group included 114 records and 46 pCR events. The ER-positive group included 164 records and 10 pCR events. AUC intervals use the DeLong method. Alt text: Two ROC curves show discrimination in the ER-negative and ER-positive subsets of GSE20194.

We fitted logistic regression models in GSE20194 with ER status, HER2 status, and tumor grade, with and without the HD_topQDA score. The adjusted odds ratio per score unit was 1.09 (95% CI, 1.06–1.12). The apparent AUC of the fitted model increased from 0.81 (95% CI, 0.76–0.87) to 0.92 (95% CI, 0.88–0.96) when the score was added. Both models were fitted and assessed in the same records.

### 4.2. Two-year recurrence in hepatocellular carcinoma

We examined recurrence within 24 months of resection, an endpoint associated with characteristics of the primary tumor (Imamura et al., 2003). We trained on TCGA-LIHC and evaluated in GSE14520 (Roessler et al., 2010). TCGA primary-tumor RNA-seq profiles came from the UCSC Xena Toil Recompute Compendium. Ensembl identifiers were mapped to HGNC symbols using org.Hs.eg.db. The GSE14520 samples analyzed used the Affymetrix HT Human Genome U133A array (GPL3921). We classified patients with recurrence by 24 months as cases and patients with at least 24 months of recurrence-free follow-up as controls. Patients censored earlier were excluded. We estimated associations of age, sex, and pathological stage with gene expression in the training cohort and residualized expression before fitting the classifier. The training cohort contained 110 cases and 76 controls. GSE14520 contained 82 cases and 126 controls. The 406 KEGG genes measured in both cohorts defined the predictor graph. In GSE14520 (Table 4), HD_topQDA had AUC 0.61, sensitivity 0.72, specificity 0.46, and balanced accuracy 0.59. Ridge had the same balanced accuracy and an AUC of 0.67. AUCs across methods ranged from 0.49 to 0.67.

**Table 4.** Classification of two-year recurrence in hepatocellular carcinoma. Models were fitted in TCGA-LIHC and applied to GSE14520.

| **Method** | **TCGA-LIHC (training)** |  |  | **GSE14520 (external)** |  |  |
|  | **Sensitivity** | **Specificity** | **ROC-AUC** | **Sensitivity** | **Specificity** | **ROC-AUC** |
|---|---|---|---|---|---|---|
| **HD_topQDA** | 0.93 | 1.00 | 1.00 | 0.72 | 0.46 | 0.61 |
| **vDLDA** | 0.65 | 0.62 | 0.72 | 0.68 | 0.39 | 0.60 |
| **mLDA** | 0.64 | 0.63 | 0.71 | 0.68 | 0.44 | 0.59 |
| **HDDA** | 0.95 | 0.67 | 0.91 | 0.89 | 0.27 | 0.65 |
| **DQDA** | 0.72 | 0.70 | 0.79 | 0.72 | 0.43 | 0.61 |
| **HDRDA** | 1.00 | 1.00 | 1.00 | 0.62 | 0.37 | 0.49 |
| **dlda** | 0.63 | 0.67 | 0.73 | 0.68 | 0.48 | 0.62 |
| **LASSO** | 0.97 | 0.28 | 0.72 | 0.89 | 0.15 | 0.58 |
| **Ridge** | 1.00 | 1.00 | 1.00 | 0.70 | 0.48 | 0.67 |
| **Elastic Net** | 0.99 | 0.16 | 0.74 | 0.95 | 0.09 | 0.59 |

HD_topQDA selected 41 of 406 genes, 24 of which formed seven connected components in the KEGG graph (Figure 6). Five selected genes, including PRKCB and CDKN2A, showed marginal differences in a post hoc Welch test with Benjamini–Hochberg adjustment. Lasso and elastic net selected 4 and 6 genes, respectively. One KEGG component included the cytokine signaling genes IL6, IL12B, IL12RB2, IL23A, IFNG, and IL15RA (Hoshida et al., 2008).

**Figure 6.**
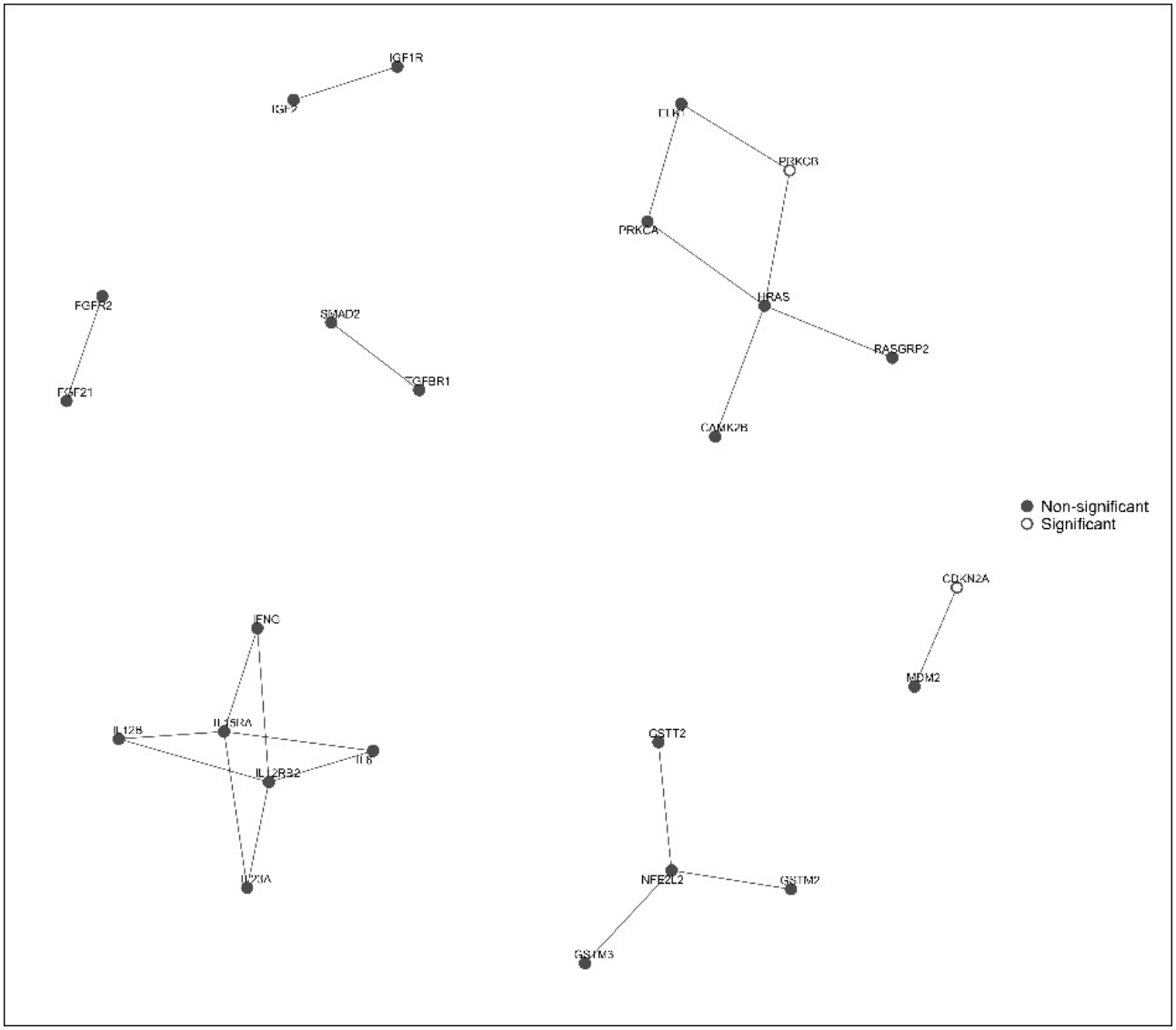
KEGG connections among genes selected for two-year HCC recurrence in TCGA-LIHC. Hollow nodes indicate an adjusted p-value below 0.05 in the post hoc Welch test. Solid nodes indicate other selected genes. Alt text: A graph shows connected groups of selected recurrence genes, with node fill indicating marginal test results.

Two other components connected HRAS with kinases and transcriptional regulators (PRKCA, PRKCB, RASGRP2, CAMK2B, and ELK1), and NFE2L2 with glutathione S-transferases (GSTM2, GSTM3, and GSTT2). These components correspond to signaling and oxidative stress pathways implicated in HCC (Wu et al., 2008; Ma et al., 2020; Tao et al., 2021).

We used limma to estimate expression differences between recurrence and non-recurrence after adjustment for age, sex, and pathological stage (Ritchie et al., 2015). Among the 20 genes with the largest absolute linear coefficients (Figure 7), FLT3 met the differential-expression threshold and had lower expression in tumors that recurred.

**Figure 7.**
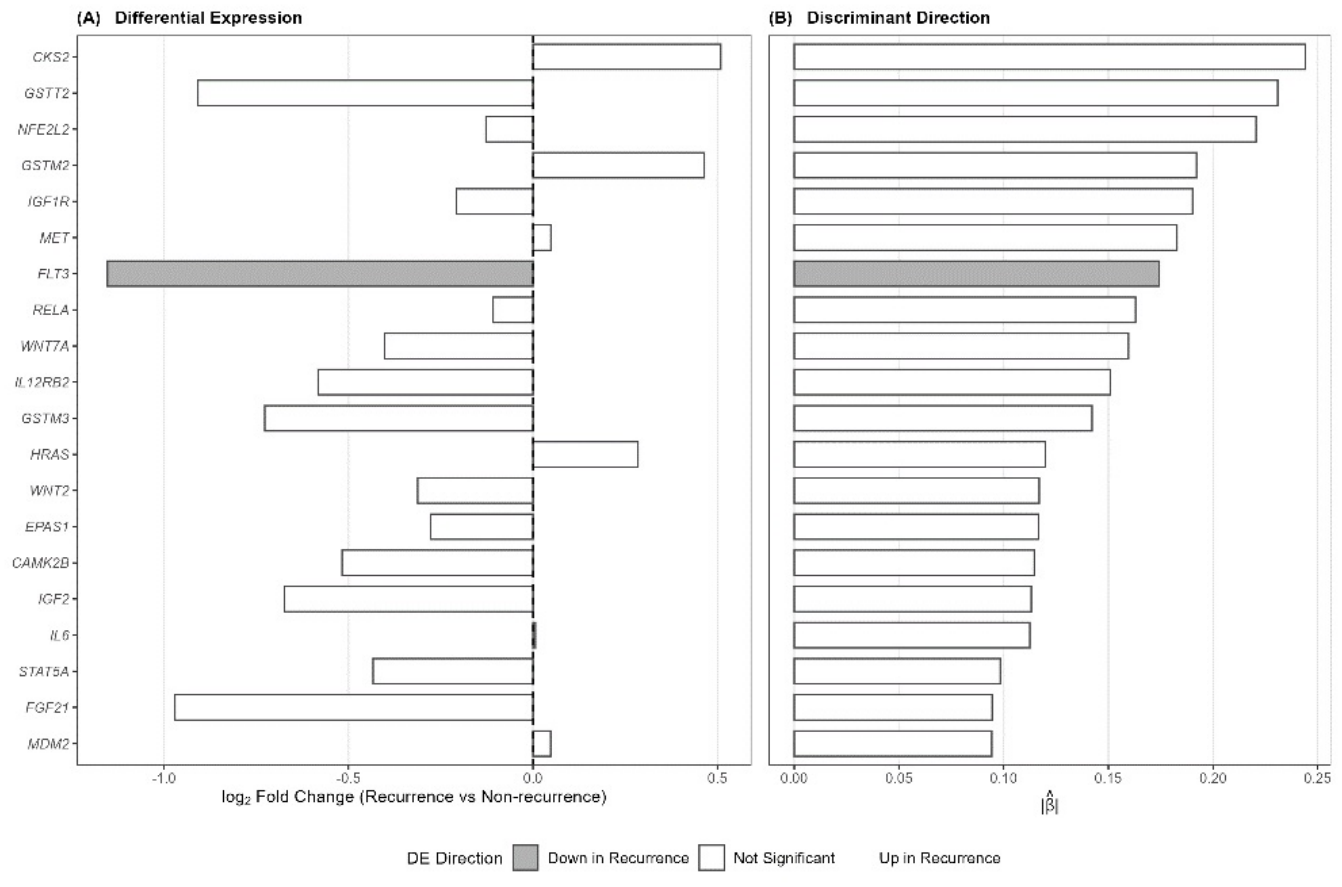
The 20 largest absolute linear coefficients for HCC recurrence. Panel A shows the adjusted limma log_2_ fold change for recurrence versus non-recurrence. Panel B shows absolute coefficient magnitudes. Gray and black indicate lower and higher expression in recurrence, respectively, among genes meeting the differential-expression threshold. White indicates the remaining genes. Alt text: Two aligned bar plots compare marginal fold changes and the magnitude of the 20 largest linear coefficients for HCC recurrence.

An exploratory Gene Ontology analysis with clusterProfiler (Yu et al., 2012) ranked cell fate commitment and epithelial cell proliferation among the leading terms (Figure 8). Other terms involved peptide hormone response and immune signaling. The analysis used all annotated human genes as the background and therefore describes the selected genes relative to that background.

**Figure 8.**
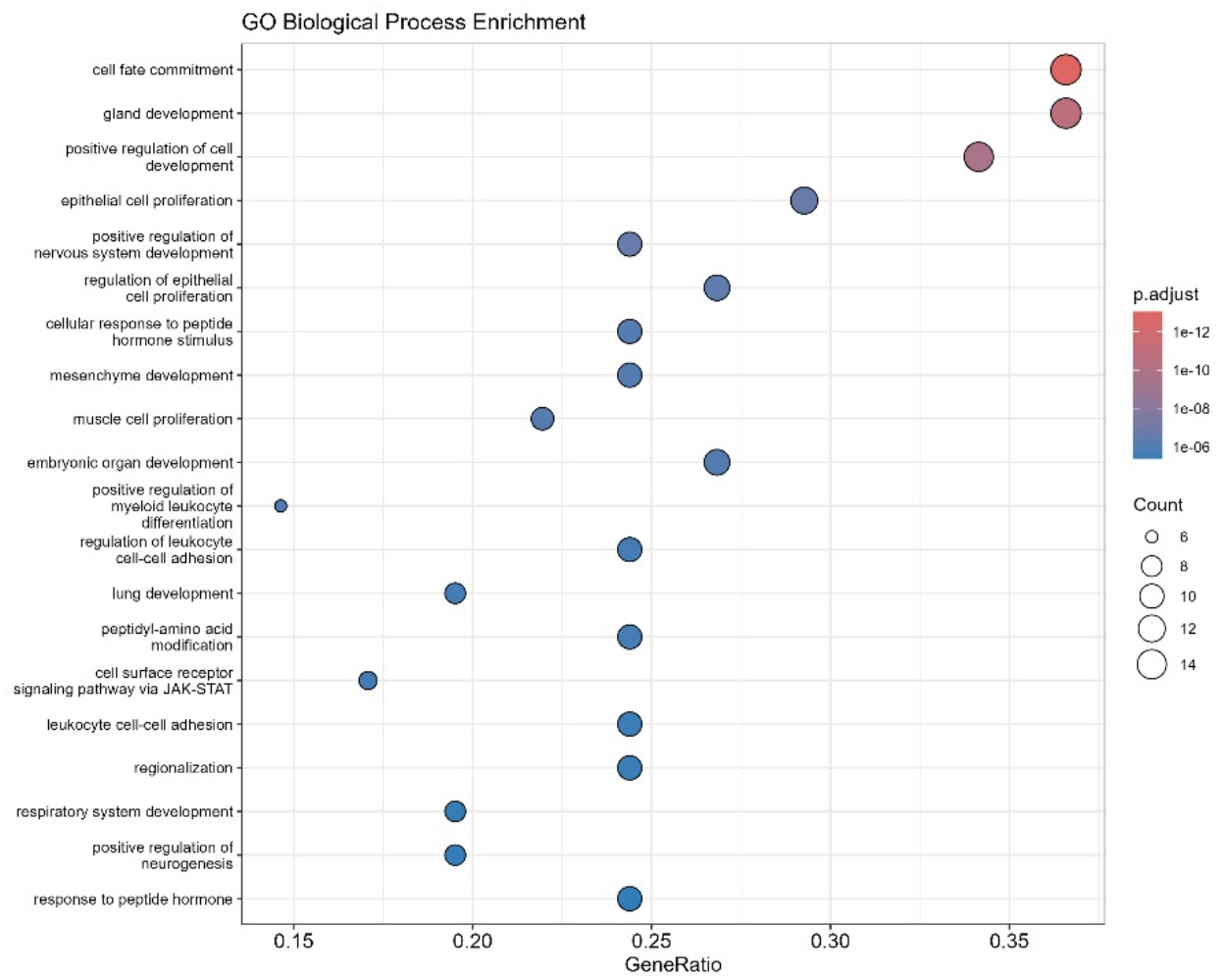
Exploratory Gene Ontology analysis of genes selected for HCC recurrence. The background comprises all annotated human genes. Point size indicates the number of selected genes annotated to each term. Color indicates the Benjamini–Hochberg adjusted p-value. Alt text: A dot plot shows leading Gene Ontology terms, with dot size indicating gene count and color indicating the adjusted p-value.

## 5. Discussion

HD_topQDA uses a graph to regularize the linear discriminant direction and estimates the class-specific precision matrices separately. The method can retain genes with small marginal mean differences when their neighbors contribute to the linear direction. The full classifier also depends on features that enter the quadratic term.

The simulation results distinguish coefficient recovery from classification. In the eigenvalue-corrected chain and irregular-graph settings, classification remained accurate with training data alone, even when many nonzero coefficients were missed. An independent reference sample drawn from the correct class distribution improved linear support recovery. Its benefit under cross-cohort covariance shift remains to be established.

In breast cancer, the score achieved an AUC of 0.84 in GSE20194. Shared records across accessions make an independent evaluation necessary. In HCC, discrimination was modest, with an AUC of 0.61 in GSE14520. That analysis applies to patients with recurrence by two years or documented recurrence-free follow-up through two years. Comparisons of sensitivity and specificity depend on the classification thresholds.

The reference topology organizes the penalty, and the fitted precision matrices capture class-specific conditional associations. A single KEGG pathway supplied the candidate genes and edges for both applications. An empirical comparison to degree-matched rewired graphs or singleton groups would quantify the contribution of the particular KEGG neighborhoods.

The estimation bound depends on covariance accuracy and restricted curvature. Exact linear support recovery also requires a minimum coefficient magnitude. Prediction consistency requires the combined linear, quadratic, and intercept errors to vanish on sets with high test probability.

A larger, biologically matched reference sample could improve estimation of the linear direction. An external covariance estimate from a different tissue, platform, or patient population introduces a shift term in the tuning bound (Appendix A5).

## Acknowledgments

OpenAI ChatGPT assisted with language editing and a pre-submission technical review.

## Data availability

The breast cancer and hepatocellular carcinoma microarray data are available from NCBI Gene Expression Omnibus under accessions GSE25066, GSE20194, and GSE14520. TCGA-LIHC expression data were obtained from the UCSC Xena Toil Recompute Compendium. The reference pathway is KEGG hsa05200.

## Supporting information

The supplementary Appendix contains proofs and additional simulations.

